# An interlocking clamp model of AraC rigidity in the absence of arabinose

**DOI:** 10.64898/2026.12.18.775382

**Authors:** Martin Wu, Robert Schleif

## Abstract

The transcriptional regulator AraC of *Escherichia coli* adopts a relatively rigid conformation in the absence of arabinose that favors transcriptional repression through DNA looping. However, the structural basis of this rigidity and the molecular role of the N-terminal regulatory arm remain incompletely understood. Here, we combine AlphaFold 3 structure prediction with all-atom molecular dynamics simulations to propose an interlocking clamp model of AraC in its repressing state. In this model, each DNA-binding domain (DBD) engages both the N-terminal arm and the region surrounding the arabinose-binding pocket of the partner dimerization domain (DD), integrating all four domains into a structurally coupled assembly. Across 20 independent simulations totaling 7 μs, the interlocking architecture was maintained, with the interaction enthalpies of the two DBD–DD interfaces approaching that of the established dimerization interface. Network analysis identified four interaction modules shared between the two DBD–DD interfaces, comprising two structured core-anchoring modules and two modules involving the flexible N-terminal arm and C-terminal tail. Despite extensive residue-pair contact turnover, interdomain association persisted throughout the analyzed trajectories. Both DBDs exhibited stronger orientational coupling to their partner DDs than to their covalently linked DDs, providing a potential structural explanation for the restricted interdomain mobility of AraC in its repressing state. The predicted interaction network is consistent with extensive genetic, physiological, and biophysical evidence and offers a molecular explanation for the differential mutational sensitivity of the N-terminal arm and DBD. Together, these findings suggest that the conformational rigidity of AraC emerges from a distributed yet dynamically plastic interdomain interaction network, providing a structural framework for understanding its arabinose-dependent regulatory switch.

## INTRODUCTION

AraC is a well-characterized transcriptional regulator of *Escherichia coli* that functions as both a repressor and an activator in response to a small-molecule ligand. In the absence of L-arabinose, AraC preferentially binds two distal DNA half-sites, araI_1_ and araO_2_, separated by approximately 210 base pairs, forming a DNA loop that represses transcription from the araBAD promoter. Upon binding arabinose, AraC shifts its binding preference to the adjacent araI_1_ and araI_2_ half-sites, releasing the DNA loop and activating transcription (Lobell and Schleif, 1990; Martin et al., 1986; Seabold and Schleif, 1998). AraC functions as a homodimer, with each subunit consisting of an N-terminal arabinose-binding and dimerization domain (DD) and a C-terminal DNA-binding domain (DBD) connected by a short interdomain linker. Although the structures of the individual domains have been determined experimentally (Rodgers and Schleif, 2009; Soisson et al., 1997), the three-dimensional organization of the domains in the intact protein and the structural basis of its arabinose-dependent regulatory switch remain incompletely understood.

A central feature of AraC regulation is the involvement of its N-terminal regulatory arm in controlling the positions and orientations of the DBDs. Multiple lines of genetic, biochemical, and structural evidence support the existence of interactions between the N-terminal arm and the DBD in the repressing state. Deletions and numerous amino acid substitutions within the arm result in constitutive activation of the araBAD promoter, demonstrating that the arm plays an active role in repression rather than being essential for transcriptional activation (Ross et al., 2003; Saviola et al., 1998). Mutations in the DBD that impair induction can be suppressed by specific substitutions in, or deletion of, the N-terminal arm, providing genetic evidence for interactions between these two regions of the protein (Saviola et al., 1998). Furthermore, systematic mutagenesis identified a set of constitutive substitutions distributed along the DNA-distal surface of the DBD, suggesting that this surface participates in interactions that stabilize the repressing state (Wu and Schleif, 2001). Direct biophysical measurements subsequently demonstrated an interaction between the DD and DBD that is weakened by arabinose binding or constitutive mutations in the N-terminal arm (Frato and Schleif, 2009). Together with crystallographic observations that the N-terminal arm folds over the bound arabinose in the DD, these findings form the basis of the light-switch mechanism of AraC regulation, in which arabinose-dependent repositioning of the arm releases the DBDs from their repressing configuration.

Despite substantial evidence supporting this mechanism, several puzzling observations remain. First, if repression depends primarily on direct interactions between the N-terminal arm and the DBD, mutations that disrupt either side of the interface might be expected to produce similar regulatory phenotypes. However, constitutive mutations are readily isolated throughout the N-terminal arm, particularly at residues 8–14, whereas they are rarely recovered in the DBD through general genetic screens (Dirla et al., 2009; Ross et al., 2003; Schleif, 2021). Although targeted mutagenesis of the DBD has identified constitutive substitutions, the pronounced asymmetry in mutational sensitivity between the two interacting regions remains unexplained. Second, biophysical experiments failed to detect appreciable binding between the isolated N-terminal arm and the DBD (Ghosh and Schleif, 2001; Rodgers et al., 2009). This observation led to a refinement of the light-switch mechanism in which the N-terminal arm adopts a specific conformation on the DD in the absence of arabinose, creating a composite surface for interaction with the DBD. The molecular organization of this interface, however, remains unknown.

Another remarkable property of AraC is its relative rigidity in the absence of arabinose. Experiments using DNA substrates in which two binding half-sites are connected by a flexible single-stranded DNA linker demonstrated that arabinose primarily alters the freedom of the DBDs to reposition relative to one another rather than their intrinsic affinity for DNA. Furthermore, artificial AraC derivatives consisting of two DBDs connected by a flexible peptide linker retain the ability to activate transcription but lose their ability to repress through DNA looping (Harmer et al., 2001).

These observations are consistent with previous findings that the DBDs are held in specific positions and orientations in the repressing state and become less constrained upon arabinose binding (Gryczynski and Schleif, 2004; Saviola et al., 1998; Seabold and Schleif, 1998). Subsequent studies have also implicated the interdomain linker in regulating the rigidity of AraC (Brown and Schleif, 2019; Seedorff and Schleif, 2011). However, how the N-terminal arms, interdomain linkers, and interactions between the globular domains collectively stabilize the rigid repressing configuration remains unclear. Moreover, previous structural models based on distance measurements between the two DBDs could not distinguish whether the N-terminal arm interacts with the DBD of its own subunit (cis) or that of its partner subunit (trans) (Rodgers and Schleif, 2008).

Recent advances in structure prediction, particularly the ability of AlphaFold 3 to model protein–DNA complexes (Abramson et al., 2024), provide an opportunity to investigate these longstanding questions. Here, we combine AlphaFold 3 structure prediction with molecular dynamics simulations to investigate the structural organization and interdomain interactions of AraC in its repressing state. Our analyses suggest a distinctive interlocking clamp architecture in which each DBD engages both the N-terminal arm and the region surrounding the arabinose-binding pocket of the partner DD. The two reciprocal trans DBD–DD interfaces, together with the central dimerization interface, integrate all four domains into a structurally coupled assembly. Molecular dynamics simulations reveal that the DBD–DD interfaces are organized into four interaction modules and maintain persistent association despite extensive rearrangement of individual residue–residue contacts. The DBDs also exhibit stronger orientational coupling to their partner DDs than to their covalently linked DDs. The predicted architecture and interaction network are consistent with extensive previous genetic, physiological, and biophysical evidence. Together, these findings suggest that the rigidity of AraC in its repressing state arises from a distributed yet dynamically plastic interdomain interaction network, providing a structural framework for understanding the differential mutational sensitivity of the N-terminal arm and DBD and the molecular basis of the light-switch mechanism.

## RESULTS

### The AlphaFold3 model of the AraC dimer

The AlphaFold3 (AF3) model of the AraC dimer bound to I_1_ and O_2_ DNA in the absence of arabinose (Fig. 1) places the two subunits in a head-to-head arrangement, with each DNA-binding domain (residues 177–292) positioned adjacent to the dimerization domain (residues 1–172) of the partner subunit, in a configuration compatible with DNA looping between distal half-sites. The globular regions of both domains exhibit generally high local prediction confidence (Fig. S1A and C). In contrast, the N-terminal arm and C-terminal tail of each subunit exhibit substantially lower predicted local distance difference test (pLDDT) scores, consistent with possible flexibility in these regions.

**Figure 1.**
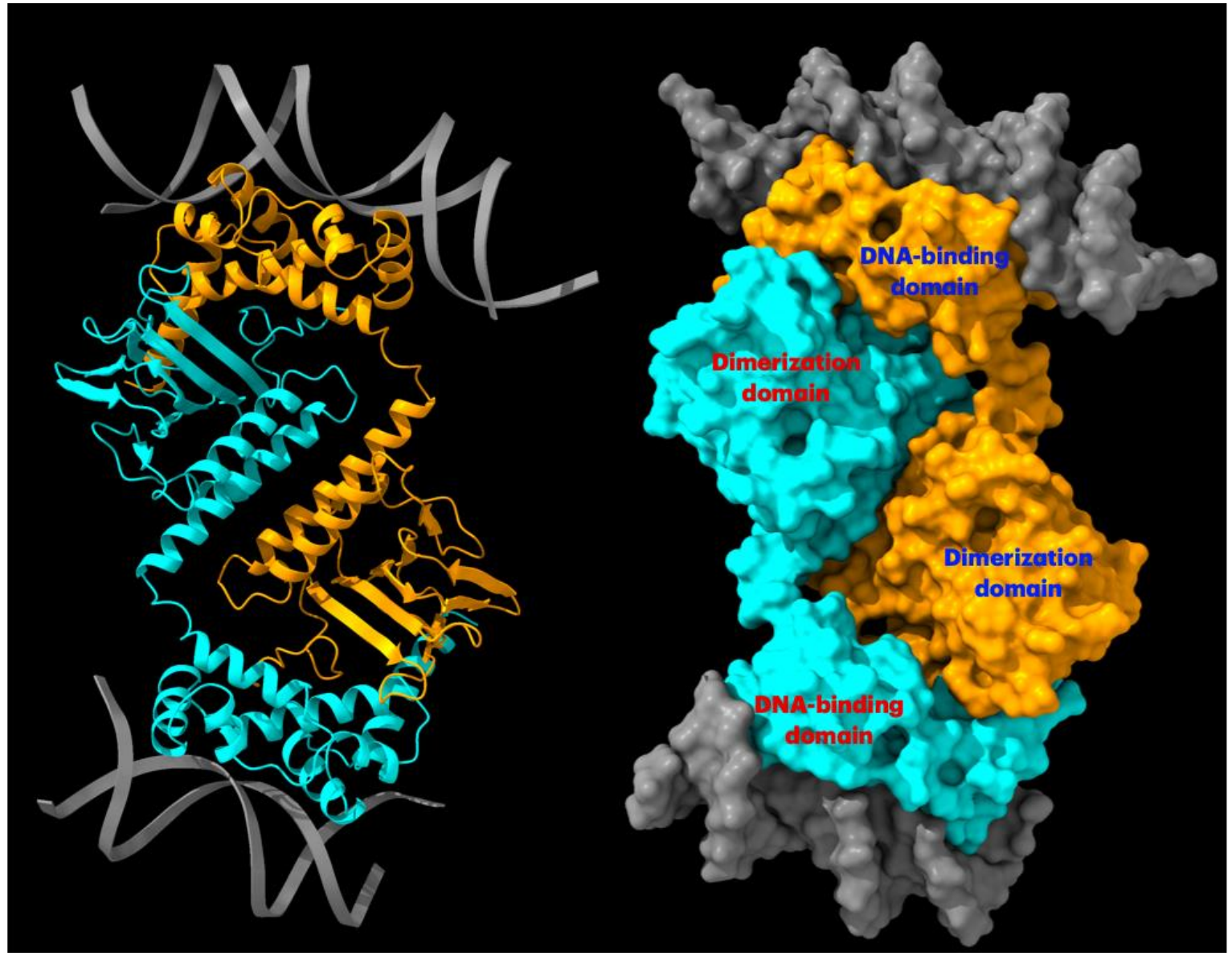
The predicted interlocking clamp architecture of AraC in the absence of arabinose. Ribbon (left) and molecular surface (right) representations of the AlphaFold3-predicted AraC homodimer bound to DNA fragments containing the I_1_ and O_2_ half-sites. The two protein subunits are shown in orange and cyan, and DNA is shown in gray. Each DNA-binding domain (DBD) packs against the dimerization domain (DD) of the partner subunit, forming two reciprocal trans DBD–DD interfaces. Together with the central DD–DD dimerization interface, these interactions integrate all four domains into an interlocking clamp that is proposed to maintain AraC in a relatively rigid configuration favorable for DNA looping and transcriptional repression.

The predicted DD closely reproduces the experimentally determined crystal structure (PDB: 2ARA), with a Cα root-mean-square deviation (RMSD) of 0.43 Å and a backbone RMSD of 0.44 Å across 118 corresponding residues. The predicted DBD likewise reproduces the dual helix–turn–helix (HTH) architecture resolved by NMR (PDB: 2K9S), including the two HTH subdomains connected by a central helix. Comparison with the 20 conformers of the NMR ensemble yielded a median Cα RMSD of 1.53 Å across 103 corresponding residues and an RMSD of 1.30 Å relative to the medoid conformer. For comparison, the median pairwise Cα RMSD among the NMR conformers was 1.01 Å, indicating that deviations of the predicted DBD from the experimentally determined structures are only modestly greater than the structural variability within the NMR ensemble. Together, these comparisons support the structural fidelity of the individual AF3-predicted domains. The novel feature of the AF3 model is therefore not the folds of the individual domains but their spatial organization and the extensive intersubunit DBD–DD interfaces, neither of which is resolved by the experimental structures of the isolated domains.

### The interlocking clamp model

The spatial organization of the four domains gives rise to a distinctive interlocking architecture (Fig. 1). The two DDs form the central core of the dimer, while the two DBDs occupy opposite ends, each packing against the DD of the partner subunit. Notably, the DNA-distal face of each DBD contacts both the region surrounding the arabinose-binding pocket and the N-terminal arm of the partner DD, bringing these two regulatory elements together within a single interdomain interface. Each DBD forms substantially more predicted contacts with the partner DD than with its own DD. The interdomain predicted aligned error (PAE) is also lower for the trans than for the cis domain pairs (∼16 Å versus ∼21 Å; Fig. S1B), although the relatively high absolute PAE values indicate uncertainty in the precise relative placement of the domains. The two reciprocal trans DBD–DD interfaces, together with the central DD–DD interface, integrate all four domains into an interlocking assembly.

This architecture provides a potential structural explanation for the experimentally observed rigidity of AraC in its repressing state (Harmer et al., 2001). Despite the presence of flexible interdomain linkers, reciprocal intersubunit interactions could restrict the relative positions and orientations of the two DBDs, maintaining a configuration favorable for DNA looping between I_1_ and O_2_. We refer to this structural model of the repressing state of AraC as the interlocking clamp model.

### Molecular dynamics simulations support favorable interdomain interactions within the clamp

To assess whether the AF3-predicted DBD–DD interfaces represent energetically favorable structural features rather than artifacts of structure prediction, we performed all-atom MD simulations of the solvated AraC dimer–DNA complex (20 independent replicates, 350 ns each). Because accurate estimation of binding free energies (ΔG) for these interdomain interfaces is challenging, particularly due to the difficulty of quantifying entropic contributions, we focused on interaction enthalpies (ΔH) as relative measures of energetic favorability. The experimentally established DD–DD dimerization interface served as an internal energetic benchmark against which to evaluate the magnitude of the DBD–DD interaction enthalpies.

The two DBD–DD interfaces exhibited remarkably similar average interaction enthalpies across the 20 MD replicates, with mean ΔH values of −59.4 ± 15.9 kcal/mol for the interface involving the O_2_-bound DBD and −59.8 ± 14.8 kcal/mol for that involving the I_1_-bound DBD (mean ± SD). Despite their nearly identical average interaction enthalpies, substantial replicate-specific energetic asymmetry was observed, with differences between the two interfaces reaching 66.9 kcal/mol and the energetically favored interface varying among replicates (Table S1). By comparison, the DD–DD interface exhibited a more favorable average interaction enthalpy and considerably lower variability, with a mean ΔH of −71.2 ± 5.5 kcal/mol. Notably, the magnitude of the mean interaction enthalpy of each DBD–DD interface was approximately 84% of that of the established dimerization interface, indicating that both interfaces make substantial favorable enthalpic contributions to the interlocking assembly. Together, these results suggest that the DD–DD interface provides a comparatively stable energetic core, whereas the two DBD–DD interfaces make substantial but more variable enthalpic contributions to the clamp architecture.

### The DBD–DD interface comprises four shared interaction modules

Across 20 independent MD replicates, we identified 1,116 unique DBD–DD residue pairs using a heavy-atom distance cutoff of 4.5 Å. An additional six pairs were identified through interaction energy decomposition. Of these 1,122 pairs, 28 were classified as anchor pairs based on a pooled mean contact frequency of at least 40% (Table S2). All 28 anchor pairs were observed in both the I_1_ and O_2_ contexts, although only 19 independently met the anchor classification criterion at both interfaces. Collectively, the anchor pairs involved 16 DBD and 15 DD residues, indicating that the interface is maintained by a distributed, many-to-many network of interactions rather than a single dominant contact.

Summing pairwise interaction energies for individual residues identified prominent energetic hotspots in both the DBD and DD (Fig. S2). The strongest DBD hotspots were R243 (−8.42 ± 2.35 kcal/mol), T241 (−6.11 ± 0.94 kcal/mol), K283 (−5.95 ± 3.49 kcal/mol), K236 (−5.64 ± 2.80 kcal/mol), and N252 (−4.76 ± 0.96 kcal/mol). The strongest DD hotspots were Y31 (−9.19 ± 1.33 kcal/mol), K43 (−7.78 ± 3.71 kcal/mol), and D37 (−7.74 ± 2.62 kcal/mol), followed by F34, L9, and R38 (mean ± SD across replicates). The cumulative interaction energies of individual residues were highly correlated between the I_1_ and O_2_ interfaces (Pearson’s r = 0.971 and 0.984 for the DBD and DD, respectively). Together, these observations indicate that the energetic contribution to the DBD–DD interface is distributed across multiple residues on both domains and that its overall energetic organization is similar between the two DNA-binding contexts.

To prioritize residue-pair interactions based on both their persistence and energetic contributions, we used a joint score that integrates contact frequency, energetic favorability, and reproducibility across replicates (Methods). The three highest-ranked interactions were N252–Y31, R243–D37, and T241–R38, each with a joint score of approximately 0.999 and mean contact frequencies of 0.86, 0.81, and 0.88, respectively. Network analysis of the 28 anchor pairs resolved four interaction modules, comprising 27 within-module anchor pairs and one bridging pair (Figs. 2 and S3). All four modules were represented at both the I_1_ and O_2_ interfaces, and all participating residues exhibited complete membership stability across consensus clustering runs. The composition and spatial organization of these modules reveal several biologically relevant features of the DBD–DD interface.

**Figure 2.**
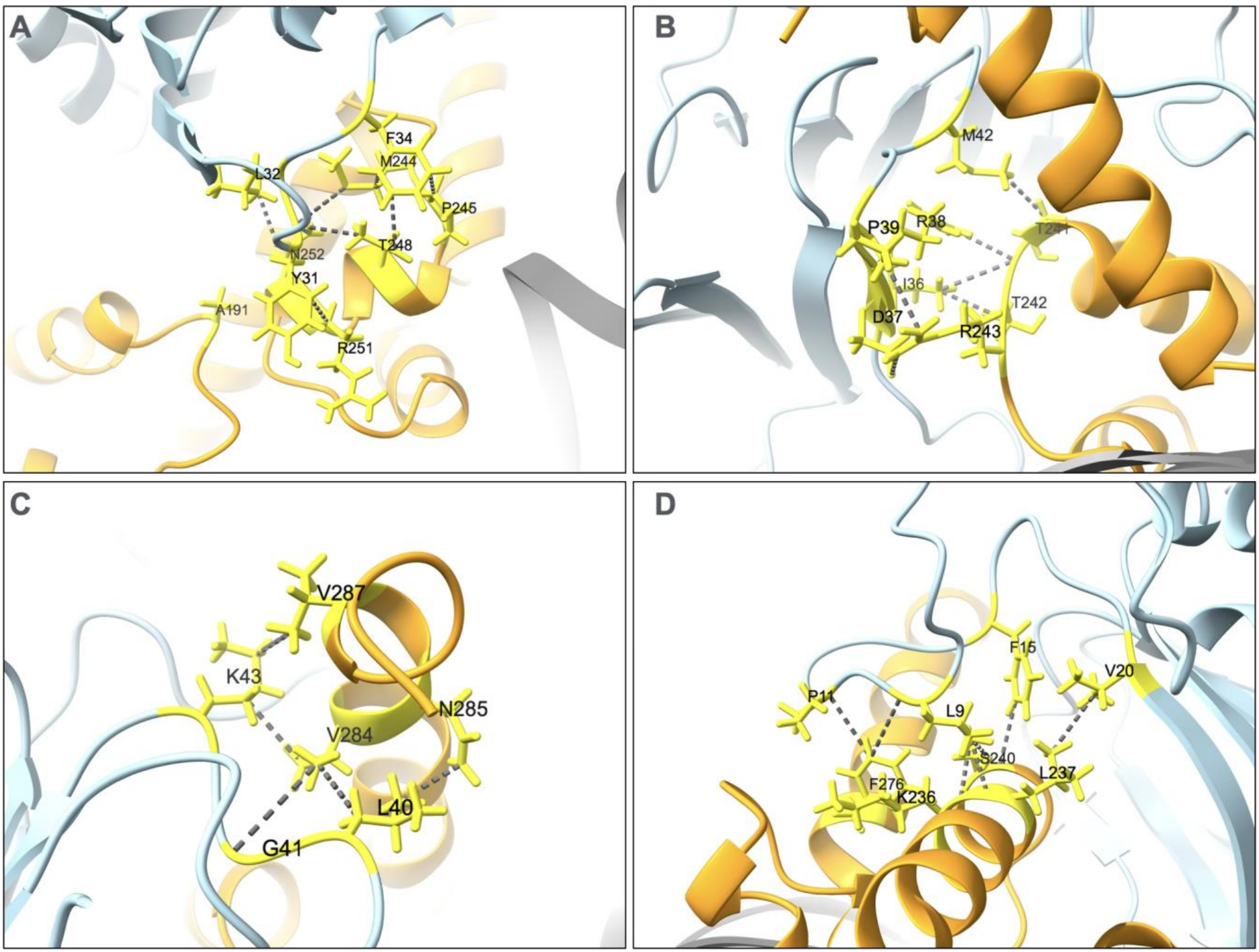
Structural organization of the four interaction modules at the AraC DBD–DD interface. Different views of the same representative MD conformation illustrate (A) M1, DD core-anchoring module; (B) M2, DBD core-anchoring module; (C) M3, C-terminal tail module; and (D) M4, N-terminal arm module. The DBD and its partner DD are shown in salmon and cyan, respectively. Residues participating in each module are highlighted as yellow sticks and labeled using AraC residue numbering. Dashed lines indicate interdomain residue-pair contacts. Together, the four modules illustrate the distributed architecture of the DBD–DD clamp.

#### Module 1: DD core-anchoring module

This module comprised nine anchor pairs involving six DBD residues (A191, M244, P245, T248, R251, and N252) and three DD residues (Y31, L32, and F34), with a cumulative pairwise ΔH of −12.52 kcal/mol. The module was centered on Y31, which formed five anchor interactions with the DBD, including highly persistent interactions with N252 and R251. Other prominent interactions included M244–F34 and N252–L32, with mean contact frequencies of 0.86 and 0.80, respectively. This module establishes direct contacts between the DNA-distal surface of the DBD and the structured body of the DD. Its substantial energetic contribution highlights the importance of direct domain–domain interactions, in addition to arm-mediated interactions, in the interdomain clamp.

#### Module 2: DBD core-anchoring module

This module comprised six anchor pairs involving three consecutive DBD residues (T241, T242, and R243) and five DD residues (I36, D37, R38, P39, and M42), with a cumulative pairwise ΔH of −11.99 kcal/mol. The R243–D37 interaction was the most energetically favorable individual residue pair identified across the entire interface (mean ΔH, −5.62 kcal/mol; mean contact frequency, 0.81), consistent with the formation of an interdomain salt bridge. R243 also interacted persistently with the neighboring P39, whereas T241 formed a highly persistent interaction with R38 and additional anchor interactions with I36 and M42. Together, these interactions establish an energetically favorable anchoring network connecting a contiguous segment of the DBD core to the structured region of the DD adjacent to the arabinose-binding pocket. A bridging interaction between T242 and F34 further connects this module to Module 1.

#### Module 3: C-terminal tail module

This module comprised five anchor pairs involving three DBD residues (V284, N285, and V287) and three DD residues (L40, G41, and K43), with a cumulative pairwise ΔH of −4.40 kcal/mol. All participating DBD residues were located within the flexible C-terminal tail. V284 formed anchor interactions with L40, G41, and K43, whereas N285 and V287 formed anchor interactions with L40 and K43, respectively. These observations provide a potential structural basis for the previously reported effects of C-terminal truncations on the arabinose responsiveness of AraC (Lee et al., 2007) (see Discussion below). Notably, although Modules 2 and 3 engage distinct sets of residues, both converge on the DD segment spanning residues 36–43, which overlaps with the region previously implicated in structural changes associated with constitutive N-terminal arm mutations (Lowe et al., 2014). This convergence identifies this segment of the DD as a prominent site of interdomain anchoring.

#### Module 4: N-terminal arm module

This module comprised seven anchor pairs involving four DBD residues (K236, L237, S240, and F276) and four DD residues (L9, P11, F15, and V20), with a cumulative pairwise ΔH of −6.27 kcal/mol. Three of the participating DD residues—L9, P11, and F15—are located within the N-terminal regulatory arm, whereas V20 lies immediately adjacent to it. L9 formed anchor interactions with K236, L237, S240, and F276, with the K236–L9 interaction making the largest energetic contribution within the module. Additional anchor interactions included F276–P11, S240–F15, and L237–V20. The involvement of both arm residues and an adjacent residue within the structured body of the DD suggests that the arm is incorporated into a broader interdomain interaction network rather than functioning as an isolated molecular latch. This organization is consistent with the central role of the N-terminal arm in stabilizing the DNA-looping configuration of AraC proposed by the light-switch mechanism (Rodgers et al., 2009; Saviola et al., 1998; Wu and Schleif, 2001).

Although the four modules define the persistent interaction architecture, a substantial fraction of the favorable pairwise interaction enthalpy was associated with less persistent contacts. The 28 anchor pairs collectively contributed −35.71 kcal/mol, whereas 322 pairs classified as transient-strong contributed −48.82 kcal/mol. K283 illustrates this distinction particularly well. Despite not participating in any anchor pair, K283 remained one of the strongest DBD energetic hotspots, forming multiple energetically favorable transient contacts with residues of the N-terminal regulatory arm, including L10, P11, G12, Y13, S14, F15, and N16, as well as K43 of the structured DD. Thus, substantial energetic contributions can arise through interactions with multiple partners without requiring any single persistent contact. Such interactions extend the connectivity of the interface beyond the four anchor modules.

The organization of the four modules was similar between the two DNA-binding contexts. Across the 28 anchor pairs, mean contact frequencies and pairwise ΔH values at the I_1_ and O_2_ interfaces were positively correlated (Pearson’s r = 0.676 and 0.905, respectively). The stronger correlation in interaction energies than in contact frequencies indicates that the energetic organization of the interface is largely conserved despite differences in the persistence of individual interactions between the two contexts.

Together, these results support a model in which the DBD–DD clamp is stabilized by multiple interaction modules involving the N-terminal arm, the C-terminal tail, and direct contacts between the structured regions of the two domains. The persistent anchor modules establish a shared interdomain interaction framework, while a broader network of transient contacts contributes additional favorable interactions and may accommodate local structural rearrangements. Such a distributed interaction architecture could allow AraC to maintain interdomain association while retaining the conformational flexibility necessary for its regulatory function.

### Dynamic organization of the DBD–DD interaction network

Analysis of domain-aligned Cα root-mean-square fluctuation (RMSF) profiles across 20 MD replicates identified two highly flexible terminal regions, encompassing residues 1–18 of the N-terminal arm and residues 278–292 of the C-terminal tail. The mean RMSF values of these regions were 4.26 ± 1.46 Å and 4.26 ± 1.37 Å, respectively, approximately six times that of the remainder of AraC (0.73 ± 0.03 Å, excluding the interdomain linker). The pronounced flexibility of these regions is consistent with their relatively low AF3 prediction confidence (Fig. S1). Despite their extensive conformational fluctuations, the arm and tail maintained at least one contact with their respective partner domains in a mean of 98.3% and 98.9% of sampled frames, respectively.

To characterize the spatial distribution of interdomain contacts, we partitioned the DBD–DD interactions into four mutually exclusive groups: arm–DBD core, DD core–tail, arm–tail, and core–core interactions, which accounted for 21.0%, 23.8%, 12.8%, and 42.4% of the mean contact count, respectively (Table S3). Notably, although none of the arm–tail residue pairs were classified as anchors, the two flexible terminal regions of opposing subunits remained in contact with each other in a mean of 92.1% of sampled frames, with an average of 5.3 residue-pair contacts per frame.

Collectively, interactions involving the flexible termini accounted for 57.6% of the DBD–DD contacts. Despite intermittent disengagement of individual interaction groups, the full DBD–DD interface remained engaged in every sampled frame across all 20 replicates. Thus, the arm and tail form a persistent, conformationally plastic embrace that further interconnects the two subunits of the interlocking clamp.

To determine whether dynamic contact exchange was primarily associated with the flexibility of the terminal regions, we quantified residue-pair contact turnover as one minus the Jaccard similarity coefficient between contact sets separated by a specified temporal lag, restricting the analysis to intervals during which the corresponding interaction group remained engaged at every sampled frame. The DD–DD dimerization interface served as an internal reference. Contact turnover increased with temporal lag for all interaction groups. At a lag of 10 ns, mean turnover reached 42.1%, 44.4%, 43.6%, and 34.1% for the arm–DBD core, DD core–tail, arm–tail, and core–core interactions, respectively, compared with 24.4% for the DD–DD dimerization interface.

Although interactions involving the flexible termini exhibited greater turnover than core–core interactions, turnover of the latter remained considerably higher than that at the DD–DD interface (mean paired difference, 9.7 percentage points; 95% CI, 7.0–12.5). Thus, extensive contact rearrangement is a general property of the DBD–DD interaction network, accentuated but not confined to its flexible terminal regions.

Despite extensive contact turnover, the overall abundance of DBD–DD contacts remained relatively stable. At a lag of 10 ns, an average of 10.2 residue-pair contacts were lost and 10.4 were gained, with an exchange balance of 0.75, comparable to that of the DD–DD dimerization interface (0.72, Table S3). Notably, although the DBD–DD and DD–DD interfaces contained comparable numbers of contacts (41.6 and 44.0, respectively), the former exhibited substantially greater contact turnover (40.5% versus 24.4%). Thus, the DBD–DD interface maintains persistent interdomain association through a considerably more dynamic network of interactions than the DD–DD dimerization interface.

As expected from their higher contact frequencies, anchor pairs exhibited substantially lower turnover than non-anchor pairs (22.6% versus 50.1% at a 10-ns lag; mean paired difference, 27.5 percentage points; 95% CI, 25.2–29.9, Table S3). Notably, anchor turnover was comparable to that of the DD–DD dimerization interface (24.4%). Although the 28 anchor pairs collectively accounted for 37.6% of the mean contact count, 11 of these pairs involved the flexible terminal regions, indicating that persistent anchoring interactions were not confined to the structured domain cores.

Together, these observations suggest that the DBD–DD interaction network comprises a persistent anchor scaffold embedded within a more dynamically exchanging network of contacts.

### DBDs exhibit stronger orientational coupling to their partner DDs than to their own DDs

Extensive residue–residue contacts were maintained at both trans DBD–DD interfaces throughout the analyzed trajectories of all 20 replicates. To characterize relative domain movements within the interlocking architecture predicted by AlphaFold3, we quantified the orientational fluctuations of each DBD relative to the DD of its partner subunit (trans) and its own DD (cis), as well as those between the two DDs, over 50–350 ns of each simulation. Angular spread within 20-ns rolling windows was used to quantify local orientational fluctuations while minimizing the contribution of slower structural drift.

In all 20 replicates, DBD orientations fluctuated less relative to their partner DDs than to their own DDs (Fig. S4). The local angular spread, summarized as the median across rolling windows and averaged across replicates, was 4.41 ± 0.60° in trans and 5.60 ± 0.45° in cis (mean ± SD), corresponding to a reduction of 21.3%. This pattern was observed for all 40 individual DBDs (mean paired difference, 1.19°; 95% CI, 1.09–1.29°; two-sided sign test across 20 independent replicates, P = 1.91 × 10^−6^). Notably, the local angular spread of the trans DBD–DD pairs was only modestly greater than that between the two DDs (3.93 ± 0.21°). Stronger trans orientational coupling was also evident from the smaller global angular spread over the entire 300-ns analysis interval (7.75° versus 8.92°) and smaller angular displacement over a 10-ns lag (6.13° versus 7.77°), with both measurements supporting stronger trans coupling in all 20 replicate-averaged comparisons. Thus, despite being covalently connected to their own DDs, the DBDs maintain more consistent relative orientations with their partner DDs, as predicted by the interlocking clamp model.

## DISCUSSION

### The interlocking clamp: a new molecular model of AraC regulation

The light-switch model of AraC regulation emerged from extensive genetic, biophysical, and structural studies implicating the N-terminal arm in controlling the positions and orientations of the DBDs. However, several observations proved difficult to reconcile with this model, including the failure to detect interactions between the isolated N-terminal arm and the DBD (Ghosh and Schleif, 2001; Rodgers et al., 2009), the scarcity of strongly constitutive mutations in the DBD, and the absence of detectable sequence covariation between the arm and the DBD. These observations ultimately led to the rejection of the light-switch model and the proposal of an alternative mechanism involving regulation of interdomain linker flexibility (Schleif, 2021).

Our results suggest that these apparent shortcomings of the light-switch model may arise not from its premise that the N-terminal arm interacts with the DBD, but from an incomplete representation of the structural architecture underlying AraC repression. Rather than being held in their repressing orientations primarily through interactions with the N-terminal arms, the DBDs engage extensive surfaces of their partner DDs, forming two reciprocal interdomain interfaces that collectively stabilize an interlocking configuration of the AraC dimer. Within this architecture, the N-terminal arm represents a regulatory component of a distributed interaction network rather than an autonomous structural switch.

The interlocking clamp model also provides a potential explanation for the restricted interdomain mobility of AraC in its repressing state. Despite being covalently connected to their own DDs through the interdomain linkers, the DBDs consistently exhibited smaller orientational fluctuations relative to their partner DDs across all 20 MD replicates. This preferential trans orientational coupling suggests that direct intersubunit interactions contribute substantially to maintaining the relative orientations of the domains. Notably, restricted interdomain mobility coexists with extensive conformational fluctuations of the N-terminal arm and C-terminal tail and considerable rearrangement of residue-pair interactions. The rigidity of AraC in its repressing state may therefore arise not from a static arrangement of interdomain contacts but from persistent association maintained by a dynamically exchanging interaction network.

The interlocking clamp model does not exclude a regulatory role for the interdomain linkers, as proposed by Schleif (Schleif, 2021). Changes in linker flexibility may contribute to the formation, stabilization, or disengagement of the clamp. Rather, the model shifts the mechanistic emphasis from arm-mediated immobilization of the DBDs or regulation of linker flexibility alone to the assembly and regulated disengagement of an extensive interdomain interaction network. This architecture provides a framework for reconciling observations that have been interpreted as evidence against the light-switch model while preserving its central insight into the regulatory importance of the N-terminal arm. Furthermore, the predicted spatial overlap between the DBD and the arabinose-binding pocket suggests a direct structural connection between ligand binding and interdomain association, introducing an additional mechanism through which arabinose may regulate DBD positioning.

### Experimental support for the predicted interaction modules

The four interaction modules identified in our simulations show extensive correspondence with previous genetic, physiological, biophysical, and structural studies of AraC. Notably, regulatory mutations occur in both the DBD and DD components of several modules, providing independent support for the functional relevance of residues participating in the predicted interdomain architecture.

#### Module 1: DD core-anchoring module

Several DBD residues within M1, including M244, T248, R251, and N252, have previously been identified as sites at which substitutions compromise repression (Reed and Schleif, 1999; Wu and Schleif, 2001). Other substitutions at N252 (N252Y and N252S) produce the opposite phenotype, impairing induction while retaining DNA-looping-mediated repression even in the presence of arabinose (Saviola et al., 1998). On the DD side, the Y31S substitution reduces repression while retaining wild-type induction activity (personal communication), whereas Y31V reduces arabinose-binding affinity by approximately 2.3-fold (Weldon and Schleif, 2006). Notably, our simulations identify Y31 as a major interaction hub contacting multiple DBD residues, including R251 and N252. The convergence of regulatory phenotypes on both sides of the predicted interface supports a role for these interactions in stabilizing the repressing configuration of AraC. Furthermore, the effects of substitutions at Y31 and N252 on arabinose binding or responsiveness raise the possibility that interactions within this module contribute to coupling ligand binding to interdomain rearrangement.

#### Module 2: DBD core-anchoring module

In molecular dynamics simulations of constitutive N-terminal arm mutants, Lowe et al. observed structural rearrangements in DD residues 37–42 that were absent from wild-type AraC (Lowe et al., 2014). This region substantially overlaps the DD component of M2. Mutational analyses further implicate R38 in both repression and induction.

Whereas R38A impaired induction while retaining repression, substitutions of R38 with aspartate or valine resulted in a tenfold increase in basal transcription accompanied by impaired induction (personal communication). Given that R38 directly participates in arabinose binding, the induction defects may reflect reduced ligand affinity, whereas the elevated basal transcription of R38D and R38V may reflect partial destabilization of the DBD–DD interface. These observations are consistent with a dual role for R38 in ligand recognition and stabilization of the repressing configuration. Notably, substitution of T241, a predicted DBD interaction partner of R38, also resulted in a strongly constitutive phenotype (Wu and Schleif, 2001). The regulatory consequences of mutations on both sides of the predicted T241–R38 interaction support the functional relevance of this region. Our simulations further identify a highly favorable interaction between R243 and D37, together with several additional contacts connecting DBD residues 241–243 to DD residues 36–42. The overlap with the DD segment perturbed by constitutive arm mutations suggests that these mutations may weaken the interdomain clamp not only by disrupting arm–DBD interactions but also by altering direct contacts between the globular domains.

#### Module 3: C-terminal tail module

The identification of persistent interactions between the C-terminal tail and the partner DD suggests that the C-terminal region contributes to the interdomain interface. Previous studies demonstrated that the final 14 residues of AraC are tightly associated with the remainder of the DBD (Harmer et al., 2001). Although deletion of the final 13 residues did not appreciably alter pBAD regulation (Wu and Schleif, 2001), Lee et al. (2007) demonstrated that C-terminal truncations could substantially increase sensitivity to arabinose without significantly increasing basal transcription (Lee et al., 2007). Notably, truncations at positions 279–282 enhanced arabinose responsiveness, whereas truncation at position 283 did not. These observations suggest that the C-terminal region contributes to the regulatory properties of AraC, although its partial disruption may not be sufficient to abolish repression. The extensive interactions of the C-terminal tail with both the structured DD and the N-terminal arm observed in our simulations provide a structural framework for investigating these effects. Notably, M2 and M3 engage neighboring regions of the DD, suggesting that direct core–core interactions and tail-mediated interactions contribute to a common interdomain interface rather than operating as isolated structural elements.

#### Module 4: N-terminal arm module

The functional relevance of M4 is particularly well supported by previous genetic and biochemical studies. Wu and Schleif (2001) proposed that L9 or L10 of the N-terminal arm interacts with a hydrophobic region of the DBD encompassing L237 and L238, based on the constitutive phenotypes of mutations at these positions (Wu and Schleif, 2001). Our simulations recover the previously proposed L9–L237 interaction and identify additional anchor interactions between L9 and K236, S240, and F276. Consistent with the predicted L9–S240 interaction, the induction defect of S240I (Reed and Schleif, 1999) could be suppressed by an alteration of the N-terminal arm involving L9 (Wu and Schleif, 2001). Systematic mutagenesis further demonstrated that most substitutions at L9 and all tested substitutions at P11 resulted in constitutivity, whereas F15L impaired induction, possibly by strengthening the arm–DBD interaction (Ross et al., 2003). Our simulations identify F276 and S240 as persistent interaction partners of P11 and F15, respectively, providing potential structural explanations for these mutational phenotypes. The regulatory importance of the V20–L237 anchor interaction is further suggested by the independent isolation of constitutive mutations at V20 (Dirla et al., 2009). Notably, M4 encompasses residues within the N-terminal arm as well as V20 immediately adjacent to it, consistent with the proposal that the arm and DD jointly form an interaction surface for the DBD (Rodgers et al., 2009).

Collectively, the correspondence between the predicted interaction modules and previously identified regulatory residues supports the proposed interlocking clamp architecture. Importantly, regulatory mutations map not only to the N-terminal arm and its predicted DBD interaction partners but also to regions of the globular DD involved in other modules. These observations suggest that the molecular basis of AraC regulation extends beyond the arm–DBD interaction and involves a broader network of interdomain contacts.

### Distributed architecture and mutational robustness of the DBD–DD clamp

The extensive interactions between the DBD and the globular portion of the DD predicted by our model provide a potential explanation for previous biophysical observations. Frato and Schleif (2009) found that deletion of residues 8–14 of the N-terminal arm abolished the arabinose-dependent component of the DD–DBD interaction but did not eliminate interdomain association (Frato and Schleif, 2009). Although the authors considered the possibility that the residual interaction was nonspecific, our model suggests that it may instead arise from interactions between the DBD and the globular portion of the DD. Conversely, the failure to detect binding between the isolated N-terminal arm and the DBD (Ghosh and Schleif, 2001) may reflect the dependence of arm–DBD interactions on the structural context provided by the larger interdomain interface. Thus, the N-terminal arm may be essential for the regulatory properties of the clamp without being sufficient to mediate stable interdomain association independently.

The distributed architecture of the clamp also provides a potential explanation for the longstanding observation that constitutive mutations are readily isolated in the N-terminal arm but are considerably more difficult to identify in the DBD. Rather than depending on a few specific residue pairs, the DBD–DD interface comprises an extensive, many-to-many network of interactions distributed across multiple structural modules. Furthermore, the persistent anchor network accounts for only a fraction of the interdomain contacts and their cumulative favorable interaction enthalpy.

The substantial energetic contributions of transient interactions, together with the maintenance of interdomain association despite extensive contact turnover, suggest considerable adaptability within the interaction network.

K283 provides a particularly illustrative example of this adaptability. Although it does not form any anchor interaction, K283 remains one of the strongest energetic hotspots in the DBD through interactions with multiple residues, particularly those of the N-terminal arm. Thus, the energetic contribution of an individual residue need not depend on a single persistent interaction partner. Conversely, the loss of interactions involving an individual DBD residue may be buffered by alternative contacts within the network. Individual DBD substitutions may therefore weaken the interdomain interaction without sufficiently destabilizing the clamp to permit efficient DNA unlooping and transcriptional activation in the absence of arabinose. Consistent with this interpretation, Wu and Schleif identified constitutive DBD mutations using targeted mutagenesis and more sensitive screening procedures, but the resulting levels of constitutive expression were substantially below the fully induced level of wild-type AraC (Wu and Schleif, 2001).

This potential mutational robustness has implications for interpreting regulatory phenotypes. A partially weakened clamp may remain sufficiently stable to maintain repression in the absence of arabinose but undergo disengagement more readily in its presence. Consistent with this possibility, the C-terminal truncations described above increased arabinose sensitivity and tolerance to IPTG without substantially increasing basal expression (Lee et al., 2007). Similarly, some DBD mutants isolated by Wu and Schleif responded strongly to D-fucose despite exhibiting relatively modest constitutivity (Wu and Schleif, 2001). Increased arabinose sensitivity and altered responses to anti-inducers may therefore provide more sensitive readouts of modest perturbations to the interdomain interaction network than constitutivity alone.

The distributed and dynamic nature of the DBD–DD interface may also explain why previous coevolution analyses failed to detect interactions between the N-terminal arm and the DBD, an observation interpreted as evidence against the light-switch mechanism (Schleif, 2021). Pairwise coevolution analysis is particularly informative when substitutions at one position impose strong selective restrictions on the identity of its interaction partner. Within a dynamically exchanging many-to-many interaction network, however, substitutions at one position may be accommodated by changes at several alternative positions or tolerated without compensatory substitutions. Selection may therefore act more strongly on the overall geometry and physicochemical properties of the interface than on the identities of specific interacting residue pairs. Such an interaction architecture could weaken individual pairwise coevolutionary signals, making the interface difficult to resolve using sequence covariation alone. The absence of detectable covariation between the N-terminal arm and the DBD therefore does not necessarily preclude their physical interaction.

### Potential functional specialization of the N-terminal arm

If the distributed architecture of the DBD–DD interface confers mutational robustness, why is the N-terminal arm particularly susceptible to constitutive mutations? One possibility is that substitutions in the arm have structural consequences extending beyond the loss of individual residue contacts. Unlike the globular DBD, the N-terminal arm is a short, conformationally plastic element whose organization depends on interactions with both the DD and the DBD. A single substitution in the arm may alter its conformation or positioning, simultaneously perturbing interactions involving multiple neighboring residues. Supporting this interpretation, Dirla et al. demonstrated that constitutive mutations, including those located outside the arm, increased the proteolytic susceptibility of the arm, suggesting destabilization of its repressing conformation (Dirla et al., 2009).

Our simulations further reveal that the interactions of the N-terminal arm extend beyond its persistent contacts with the structured region of the DBD. The arm also engages extensively with the flexible C-terminal tail, forming a dynamic network of interactions that connects different regions of the interdomain interface. Consequently, the structural effects of an arm mutation may extend beyond disruption of the N-terminal arm module itself, potentially altering the organization of the broader interaction network. This contrasts with the potentially more localized effects of individual substitutions within the structured DBD.

The regulatory significance of the arm may therefore derive from its structural plasticity and its capacity to adopt alternative conformations in response to arabinose binding, rather than from a uniquely dominant contribution to interdomain stabilization. Whereas direct interactions between the structured domains provide substantial enthalpic stabilization of the clamp, the N-terminal arm is positioned to couple changes associated with ligand binding to the organization of the interdomain interface. More generally, the structural determinants of clamp stability need not coincide with the principal determinants of its regulatory control.

### Implications for the mechanism of arabinose induction

The interlocking clamp architecture raises a fundamental question concerning the sequence of structural events leading to arabinose induction. In our model, the DBD partially occludes the arabinose-binding pocket in the repressing configuration. Whereas the classical light-switch mechanism emphasizes arabinose binding as the event that triggers DBD release through repositioning of the N-terminal arm, our model raises the possibility that at least partial disengagement of the DBD precedes arabinose binding.

The dynamic organization of the DBD–DD interface provides a potential structural basis for this alternative mechanism. Although the interface remained engaged throughout the sampled trajectories, individual contact groups underwent intermittent disengagement, and substantial variability was observed in the contact organization and interaction enthalpies of the two DBD–DD interfaces. Such conformational plasticity may permit local opening of the interface without requiring complete dissociation of the clamp. Spontaneous interdomain movements could transiently expose the arabinose-binding pocket, allowing arabinose to bind and stabilize an alternative conformation of the N-terminal arm that disfavors clamp reformation.

In this scenario, arabinose may promote induction by capturing a transiently accessible conformation and shifting the conformational equilibrium away from the repressing state, rather than solely by initiating the release of an otherwise stably associated DBD. Mutations that perturb the N-terminal arm may similarly shift this equilibrium toward activation-competent conformations, even in the absence of arabinose. In contrast, modest perturbations elsewhere in the distributed interaction network may facilitate arabinose-dependent clamp disengagement without substantially compromising repression, potentially explaining why some mutations increase arabinose sensitivity without producing strong constitutivity.

Although our simulations do not establish whether the observed interdomain fluctuations are sufficient to permit arabinose binding, the sequence of structural events leading to induction, or the energetics of clamp dissociation, the interlocking clamp model suggests how AraC may reconcile two competing regulatory requirements: robust repression despite spontaneous structural fluctuations and sensitive induction in response to arabinose. In this framework, regulatory switching emerges from the interplay between distributed interdomain stabilization, intrinsic conformational dynamics, and ligand-dependent modulation of interdomain association.

### Limitations of the study

Several limitations should be considered when interpreting our results. First, although the reproducibility of interdomain interactions and orientational coupling across 20 independent MD simulations supports the robustness of the proposed architecture within the sampled conformational space, the persistence of these interfaces does not establish that the predicted arrangement is thermodynamically preferred. The finite simulation timescale also cannot exclude slower conformational transitions or alternative interdomain configurations. Second, the simulations were performed with AraC bound to separate DNA fragments containing the I_1_ and O_2_ half-sites rather than to a continuous, supercoiled DNA molecule. Consequently, the model does not capture the mechanical effects of DNA looping, including bending, torsional strain, and topological restrictions, which may influence the relative orientations of the DBDs and the stability of the interlocking clamp. Third, the MM/GBSA-derived energetic estimates do not account for configurational entropy and should therefore be interpreted as comparative measures of interaction energetics rather than binding free energies. Fourth, our analysis was restricted to the proposed repressing state of AraC. Arabinose was not among the ligands supported by the AlphaFold Server used in this study, precluding direct prediction of the arabinose-bound complex using the same approach. How arabinose binding reorganizes the interdomain interaction network and promotes clamp disengagement thus remains to be determined. Finally, despite its consistency with previous genetic, biochemical, and biophysical observations, the interlocking clamp remains a computationally derived model requiring direct experimental validation. Structure-guided mutagenesis, engineered disulfide crosslinking across the predicted trans DBD–DD interfaces, and interdomain distance measurements could test the proposed architecture and its regulatory significance. Recent advances in cryo-electron microscopy (Horne et al., 2021) also raise the possibility of directly determining the structure of full-length AraC in its repressing state.

## METHODS

### AraC dimer–I_1_/O_2_ DNA model construction

A structural model of the full-length AraC dimer (residues 1–292 of each subunit) bound to the *araI*_1_ and *araO*_2_ half-sites was predicted with AlphaFold3 using the AlphaFold Server. The input comprised two AraC chains and four DNA strands forming two separate 25-bp duplexes containing the I_1_ (5′-GCCATAGCATTTTTATCCATAAGAT-3′) and O_2_ (5′-AGAAGAAACCAATTGTCCATATTGC-3′) half-sites. Because the two duplexes are not connected, the model captures the binding of each DBD to its half-site but not the intervening ∼210-bp DNA loop. Five predictions were performed with random seeds 50588965, 1579400456, 188665116, 2134317843, and 958290402, yielding 25 models. All 25 models exhibited the trans DBD–DD arrangement, with no cis DBD–DD contacts. The top-ranked model of the first prediction was used as the starting structure for all MD simulations. Its core Cα RMSD relative to the other 24 models ranged from 0.4 to 2.6 Å (median, 1.0 Å).

### Molecular dynamics simulation protocol

All-atom molecular dynamics (MD) simulations of the AraC dimer bound to the I_1_ and O_2_ DNA sites were performed using AMBER 26 with the GPU-accelerated PMEMD engine (pmemd.cuda) (Salomon-Ferrer et al., 2013). The protein and DNA were parameterized using the ff19SB (Tian et al., 2020) and OL21 force fields (Zgarbová et al., 2021), respectively. The complex was solvated in a truncated octahedral box of explicit OPC water (Izadi et al., 2014) with a minimum solute-to-boundary distance of 15 Å. OPC-compatible ion parameters (frcmod.ionslm_1264_opc) and mbondi3 atomic radii were used. A total of 280 Na^+^ and 178 Cl^−^ ions were added to neutralize the system and establish a nominal NaCl concentration of 0.15 M.

Energy minimization was performed in three successive stages (21,000 steps total) using steepest descent followed by conjugate gradient. Harmonic positional restraints were progressively reduced from 10 kcal mol^−1^ Å^−2^ on solute heavy atoms to 5 kcal mol^−1^ Å^−2^ on protein and DNA backbone atoms and terminal nucleotide heavy atoms, and finally to 2 kcal mol^−1^ Å^−2^ on terminal nucleotide heavy atoms alone. The system was heated from 100 to 300 K over 100 ps under NVT conditions with the second-stage restraints. Equilibration was performed at 300 K and 1 atm under NPT conditions for 5 ns. Positional restraint weights were reduced to 5, 2, and 1 kcal mol^−1^ Å^−2^ during three successive 1-ns stages using a Berendsen barostat (relaxation time, 4 ps). During the final 2 ns, positional restraints were replaced with terminal base-pair distance restraints, and pressure regulation was switched to a Monte Carlo barostat.

Twenty independent production simulations of 350 ns each were performed, yielding an aggregate simulation time of 7 μs. Distinct random seeds were assigned to each replicate and successive simulation stage. Production simulations employed a Langevin thermostat (300 K; collision frequency, 2 ps^−1^) and an isotropic Monte Carlo barostat (1 atm). Periodic boundary conditions were applied, with long-range electrostatics calculated using the particle mesh Ewald method and a real-space nonbonded cutoff of 9 Å. Bonds involving hydrogen atoms were constrained using SHAKE, allowing a 2-fs integration time step.

To suppress DNA end fraying, flat-bottom distance restraints were applied to Watson–Crick hydrogen-bond donor–acceptor heavy-atom pairs of the terminal two base pairs at each end of both duplexes (20 restraints in total). The restraint potential was zero between 2.5 and 3.3 Å, with quadratic penalties outside this range (energy coefficient, 20 kcal mol^−1^ Å^−2^) and linear extensions below 1.5 Å and above 4.5 Å. No positional restraints were applied during production.

Trajectory coordinates were saved every 10 ps in NetCDF format. Unless otherwise specified, structural and dynamical analyses were performed over 50–350 ns at 100-ps intervals, yielding 3,000 frames per replicate.

### Domain–domain interaction energies and per-residue energy decomposition

Interaction energies were estimated for the two trans DBD–DD interfaces (DBD_a_–DD_b_ and DBD_b_–DD_a_) and the dimerization interface (DD_a_–DD_b_) using the molecular mechanics/generalized Born surface area (MM/GBSA) method implemented in AmberTools25 (Case et al., 2023). Explicit water molecules and ions were removed, and the complex was reimaged and aligned to the first sampled configuration using CPPTRAJ.

To account for the surrounding protein–DNA environment, interaction enthalpies were calculated using an *in situ* four-state inclusion–exclusion scheme:

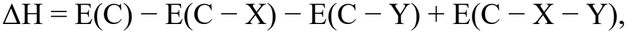

where C denotes the intact AraC–DNA complex, X and Y denote the two interacting domains, and E comprises the van der Waals, Coulombic, polar solvation, and nonpolar solvation energy terms. Separate topologies and trajectories for the four configurations were generated from identical snapshots using CPPTRAJ, without additional structural relaxation.

MM/GBSA calculations employed the GBneck2 implicit solvent model (Nguyen et al., 2013) (igb = 8), mbondi3 atomic radii, a salt concentration of 0.15 M, an internal dielectric constant of 1.0, and a surface tension coefficient of 0.0072 kcal mol^−1^ Å^−2^ with zero offset. No additional Coulombic energy scaling was applied. Because configurational entropy was not evaluated, ΔH was interpreted as a comparative measure of interaction energetics rather than binding free energy. Interaction enthalpies were averaged within each replicate, and means and standard deviations were calculated across replicates. The DD–DD interface served as an internal energetic reference.

Pairwise residue energy decomposition was performed on the intact AraC–DNA complex using MMPBSA.py (idecomp = 3) with identical solvation parameters. Only residue pairs spanning the interacting domains were retained, and their interaction energies were averaged across snapshots within each replicate. These decomposition energies provided complementary, rather than strictly additive, measures of the four-state ΔH.

### Identification of anchor pairs, energetic hotspots, and interaction modules

Residue–residue contacts at the two trans DBD–DD interfaces were identified using MDAnalysis (Gowers et al., 2016; Michaud-Agrawal et al., 2011) with a heavy-atom distance cutoff of 4.5 Å. Contact frequency was defined as the fraction of sampled frames in which a residue pair was in contact. The residue-pair dataset comprised the union of pairs identified by contact analysis and energy decomposition.

Contact frequencies and pairwise interaction energies were averaged across replicates separately for each interface, assigning zero to missing pair entries for aggregation. Values were subsequently pooled across I_1_ and O_2_ using a common AraC residue numbering scheme. For pairs represented in only one interface dataset, the available value was retained.

Residue pairs with a pooled mean contact frequency of at least 40% were classified as anchor pairs. To characterize less persistent interactions, a normalized interaction energy was calculated by dividing the mean pairwise ΔH by the mean contact frequency separately for each interface, provided the contact frequency was at least 2%. Available interface-specific ratios were then averaged. Non-anchor pairs with normalized interaction energies at or above the 66.7th percentile in energetic favorability were classified as transient-strong The remaining pairs were classified as negligible.

Residue-level energetic contributions were calculated by summing pairwise ΔH values across all partners in the opposing domain, including both favorable and unfavorable contributions.

Pairwise energies were pooled across available interfaces within each replicate before summation, and means and standard deviations were calculated across replicates. Residues were ranked separately within the DBD and DD by cumulative mean ΔH to identify energetic hotspots. These estimates describe energetic contributions within the wild-type interface rather than mutational effects on binding free energy.

For module identification, residue pairs were assigned a joint score combining contact frequency, energetic favorability, and reproducibility. Energetic favorability was defined as the negative of ΔH, with unfavorable values set to zero for ranking. Contact and energy reproducibility were quantified as the fractions of the 40 replicate–interface combinations in which the corresponding percentile ranks were at least 0.5. The joint score was calculated as the geometric mean of the pooled contact and energy percentile ranks multiplied by the geometric mean of their reproducibility fractions.

Interaction modules were identified by consensus Louvain community detection on a weighted residue-level network. Pairs with a pooled contact frequency of at least 40% and a joint score at or above the 75th percentile were retained, up to a maximum of 150 pairs. Interdomain edges were weighted by the joint score. To promote spatially coherent modules, intradomain edges were added between residues with Cα–Cα distances below 10 Å in the reference structure, with weights decreasing linearly from 0.3 to zero at the cutoff. Louvain clustering (Blondel et al., 2008) was performed 100 times with distinct random seeds at a resolution of 0.5. Residue co-clustering probabilities were used to construct a consensus network (probability threshold ≥ 0.5), which was partitioned by a final Louvain run at the same resolution. Residue assignment stability was defined as the mean co-clustering probability with other members of the assigned module. Pairs connecting different modules were classified as bridging interactions. Cumulative module interaction enthalpies were calculated by summing the mean ΔH values of within-module anchor pairs.

### Dynamics of the DBD–DD interaction network

Conformational flexibility was quantified using per-residue Cα root-mean-square fluctuations (RMSF) after independent Kabsch alignment (Kabsch, 1976) of each domain to its first sampled conformation using structured reference regions (DD, residues 45–165; DBD, residues 185–255). RMSF profiles were averaged across subunits within each replicate, and the median profile across replicates was used to identify flexible terminal boundaries after five-residue running median smoothing. Moving inward from each terminus, the flexible region was defined as the segment preceding five consecutive residues with RMSF at or below a core-specific threshold: the greater of the core median plus three scaled median absolute deviations or 1.5 times the core median. Regional RMSF values were calculated from unsmoothed profiles, excluding the interdomain linker (residues 173–176).

Based on the RMSF-derived boundaries, residues 1–18 and 278–292 were designated as the N-terminal arm and C-terminal tail, respectively, and residues 19–172 and 177–277 as the DD and DBD cores. Using the 4.5-Å heavy-atom cutoff, DBD–DD contacts were partitioned into four mutually exclusive groups: arm–DBD core, DD core–tail, arm–tail, and core–core. Regional engagement was defined by the presence of at least one residue-pair contact, and each group’s contribution was quantified as its fraction of the mean total contact count. The pooled anchor set was used to distinguish anchor and non-anchor contacts at both interfaces.

Contact turnover was quantified as one minus the Jaccard similarity coefficient between residue-pair contact sets separated by temporal lags of 0.1, 1, 5, and 10 ns. To distinguish contact rearrangement from disengagement, turnover was calculated only over intervals in which the corresponding interaction group remained engaged at every sampled frame. Turnover was evaluated separately for each interaction group and for anchor and non-anchor contacts, using the DD–DD interface as an internal reference.

Contact gains and losses between lag-separated frames were quantified to assess changes in contact abundance. Exchange balance was defined as one minus the sum of absolute net changes in contact count divided by the sum of contact gains and losses across intervals. This metric ranges from zero (exclusively unbalanced changes) to one (equal gains and losses within each interval). Measurements were averaged across subunits or trans interfaces within each replicate before calculating means and standard deviations across the 20 replicates. Paired differences between interaction groups were summarized with 95% confidence intervals calculated using the Student’s *t* distribution.

### Domain orientational coupling

Domain orientations were determined by Kabsch alignment of backbone atoms (N, Cα, C, and O) within the structured DD (residues 19–172) and DBD (residues 177–277) cores to their corresponding coordinates in the first analyzed frame. Relative rotation matrices were calculated for the two trans DBD–DD pairs, the two cis DBD–DD pairs, and the DD–DD pair, eliminating overall rigid-body rotation of the complex.

Local angular spread was quantified as the root-mean-square geodesic angular deviation from the mean relative orientation within complete, centered 20-ns sliding windows. Mean orientations were obtained by projecting the arithmetic mean of the rotation matrices onto the space of proper rotations (SO(3)). Global angular spread was calculated analogously over the entire analysis interval. Relative angular displacement was quantified as the geodesic distance between orientations separated by a 10-ns lag.

For each replicate, median local angular spread, global angular spread, and median 10-ns angular displacement were calculated for each domain pair and averaged separately across the two trans and two cis pairs. Trans–cis differences were evaluated using paired replicate-level comparisons, with 95% confidence intervals calculated using the Student’s *t* distribution. Directional consistency across replicates was assessed using an exact two-sided sign test. Individual DBDs and trajectory windows were not treated as independent observations.

## ACKNOWLEDGEMENT

The authors acknowledge Research Computing at The University of Virginia for providing computational resources and technical support that have contributed to the results reported within this publication.

## REFERENCES

Abramson, J., Adler, J., Dunger, J., Evans, R., Green, T., Pritzel, A., Ronneberger, O., Willmore, L., Ballard, A.J., Bambrick, J., Bodenstein, S.W., Evans, D.A., Hung, C.-C., O’Neill, M., Reiman, D., Tunyasuvunakool, K., Wu, Z., Žemgulytė, A., Arvaniti, E., Beattie, C., Bertolli, O., Bridgland, A., Cherepanov, A., Congreve, M., Cowen-Rivers, A.I., Cowie, A., Figurnov, M., Fuchs, F.B., Gladman, H., Jain, R., Khan, Y.A., Low, C.M.R., Perlin, K., Potapenko, A., Savy, P., Singh, S., Stecula, A., Thillaisundaram, A., Tong, C., Yakneen, S., Zhong, E.D., Zielinski, M., Žídek, A., Bapst, V., Kohli, P., Jaderberg, M., Hassabis, D., Jumper, J.M., 2024. Accurate structure prediction of biomolecular interactions with AlphaFold 3. Nature 630, 493–500.

Blondel, V.D., Guillaume, J.-L., Lambiotte, R., Lefebvre, E., 2008. Fast unfolding of communities in large networks. J. Stat. Mech. Theory Exp. 2008, P10008.

Brown, M.J., Schleif, R., 2019. Helical behavior of the interdomain linker of the Escherichia coli AraC protein. Biochemistry 58, 2867–2874.

Case, D.A., Aktulga, H.M., Belfon, K., Cerutti, D.S., Cisneros, G.A., Cruzeiro, V.W.D., Forouzesh, N., Giese, T.J., Götz, A.W., Gohlke, H., Izadi, S., Kasavajhala, K., Kaymak, M.C., King, E., Kurtzman, T., Lee, T.-S., Li, P., Liu, J., Luchko, T., Luo, R., Manathunga, M., Machado, M.R., Nguyen, H.M., O’Hearn, K.A., Onufriev, A.V., Pan, F., Pantano, S., Qi, R., Rahnamoun, A., Risheh, A., Schott-Verdugo, S., Shajan, A., Swails, J., Wang, J., Wei, H., Wu, X., Wu, Y., Zhang, S., Zhao, S., Zhu, Q., Cheatham, T.E., III, Roe, D.R., Roitberg, A., Simmerling, C., York, D.M., Nagan, M.C., Merz, K.M., Jr., 2023. AmberTools. J. Chem. Inf. Model. 63, 6183–6191.

Dirla, S., Chien, J.Y.-H., Schleif, R., 2009. Constitutive mutations in the Escherichia coli AraC protein. J. Bacteriol. 191, 2668–2674.

Frato, K.E., Schleif, R.F., 2009. A DNA-assisted binding assay for weak protein–protein interactions. J. Mol. Biol. 394, 805–814.

Ghosh, M., Schleif, R.F., 2001. Biophysical evidence of arm-domain interactions in AraC. Anal. Biochem. 295, 107–112.

Gowers, R.J., Linke, M., Barnoud, J., Reddy, T.J.E., Melo, M.N., Seyler, S.L., Dotson, D.L., Domanski, J., Buchoux, S., Kenney, I.M., Beckstein, O., 2016. MDAnalysis: A Python package for the rapid analysis of molecular dynamics simulations. In: Benthall, S., Rostrup, S. (Eds.), Proceedings of the 15th Python in Science Conference, Austin, TX, pp. 98–105.

Gryczynski, U., Schleif, R., 2004. A portable allosteric mechanism. Proteins 57, 9–11.

Harmer, T., Wu, M., Schleif, R., 2001. The role of rigidity in DNA looping-unlooping by AraC. Proc. Natl. Acad. Sci. U.S.A. 98, 427–431.

Horne, C.R., Venugopal, H., Panjikar, S., Wood, D.M., Henrickson, A., Brookes, E., North, R.A., Murphy, J.M., Friemann, R., Griffin, M.D.W., Ramm, G., Demeler, B., Dobson, R.C.J., 2021. Mechanism of NanR gene repression and allosteric induction of bacterial sialic acid metabolism. Nat. Commun. 12, 1988.

Izadi, S., Anandakrishnan, R., Onufriev, A.V., 2014. Building water models: A different approach. J. Phys. Chem. Lett. 5, 3863–3871.

Kabsch, W., 1976. A solution for the best rotation to relate two sets of vectors. Acta Crystallogr. A 32, 922–923.

Lee, S.K., Chou, H.H., Pfleger, B.F., Newman, J.D., Yoshikuni, Y., Keasling, J.D., 2007. Directed evolution of AraC for improved compatibility of arabinose- and lactose-inducible promoters. Appl. Environ. Microbiol. 73, 5711–5715.

Lobell, R.B., Schleif, R.F., 1990. DNA looping and unlooping by AraC protein. Science 250, 528–532.

Lowe, M., Gullotti, D., Damjanovic, A., Cheng, A., Dirla, S., Schleif, R., 2014. Computational and experimental investigation of constitutive behavior in AraC. Proteins 82, 3385–3396.

Martin, K., Huo, L., Schleif, R.F., 1986. The DNA loop model for ara repression: AraC protein occupies the proposed loop sites in vivo and repression-negative mutations lie in these same sites. Proc. Natl. Acad. Sci. U.S.A. 83, 3654–3658.

Michaud-Agrawal, N., Denning, E.J., Woolf, T.B., Beckstein, O., 2011. MDAnalysis: A toolkit for the analysis of molecular dynamics simulations. J. Comput. Chem. 32, 2319–2327.

Nguyen, H., Roe, D.R., Simmerling, C., 2013. Improved generalized Born solvent model parameters for protein simulations. J. Chem. Theory Comput. 9, 2020–2034.

Reed, W.L., Schleif, R.F., 1999. Hemiplegic mutations in AraC protein. J. Mol. Biol. 294, 417–425.

Rodgers, M.E., Holder, N.D., Dirla, S., Schleif, R., 2009. Functional modes of the regulatory arm of AraC. Proteins 74, 81–91.

Rodgers, M.E., Schleif, R., 2008. DNA tape measurements of AraC. Nucleic Acids Res. 36, 404–410.

Rodgers, M.E., Schleif, R., 2009. Solution structure of the DNA binding domain of AraC protein. Proteins 77, 202–208.

Roe, D.R., Cheatham, T.E., III, 2013. PTRAJ and CPPTRAJ: Software for processing and analysis of molecular dynamics trajectory data. J. Chem. Theory Comput. 9, 3084–3095.

Ross, J.J., Gryczynski, U., Schleif, R., 2003. Mutational analysis of residue roles in AraC function. J. Mol. Biol. 328, 85–93.

Salomon-Ferrer, R., Götz, A.W., Poole, D., Le Grand, S., Walker, R.C., 2013. Routine microsecond molecular dynamics simulations with AMBER on GPUs. 2. Explicit solvent particle mesh Ewald. J. Chem. Theory Comput. 9, 3878–3888.

Saviola, B., Seabold, R., Schleif, R.F., 1998. Arm-domain interactions in AraC. J. Mol. Biol. 278, 539–548.

Schleif, R., 2022. A career’s work, the L-arabinose operon: How it functions and how we learned it. EcoSal Plus 10, eESP-0012-2021.

Seabold, R.R., Schleif, R.F., 1998. Apo-AraC actively seeks to loop. J. Mol. Biol. 278, 529–538.

Seedorff, J., Schleif, R., 2011. Active role of the interdomain linker of AraC. J. Bacteriol. 193, 5737–5746.

Soisson, S.M., MacDougall-Shackleton, B., Schleif, R., Wolberger, C., 1997. Structural basis for ligand-regulated oligomerization of AraC. Science 276, 421–425.

Tian, C., Kasavajhala, K., Belfon, K.A.A., Raguette, L., Huang, A., Migues, A.N., Bickel, J., Wang, Y., Pincay, J., Wu, Q., Simmerling, C., 2020. ff19SB: Amino-acid-specific protein backbone parameters trained against quantum mechanics energy surfaces in solution. J. Chem. Theory Comput. 16, 528–552.

Weldon, J.E., Schleif, R.F., 2006. Specific interactions by the N-terminal arm inhibit self-association of the AraC dimerization domain. Protein Sci. 15, 2828–2835.

Wu, M., Schleif, R., 2001. Mapping arm-DNA-binding domain interactions in AraC. J. Mol. Biol. 307, 1001–1009.

Zgarbová, M., Šponer, J., Jurečka, P., 2021. Z-DNA as a touchstone for additive empirical force fields and a refinement of the alpha/gamma DNA torsions for AMBER. J. Chem. Theory Comput. 17, 6292–6301.

