## Supplementary materials for "An interlocking clamp model of AraC rigidity in the absence of arabinose"

### Supplementary text

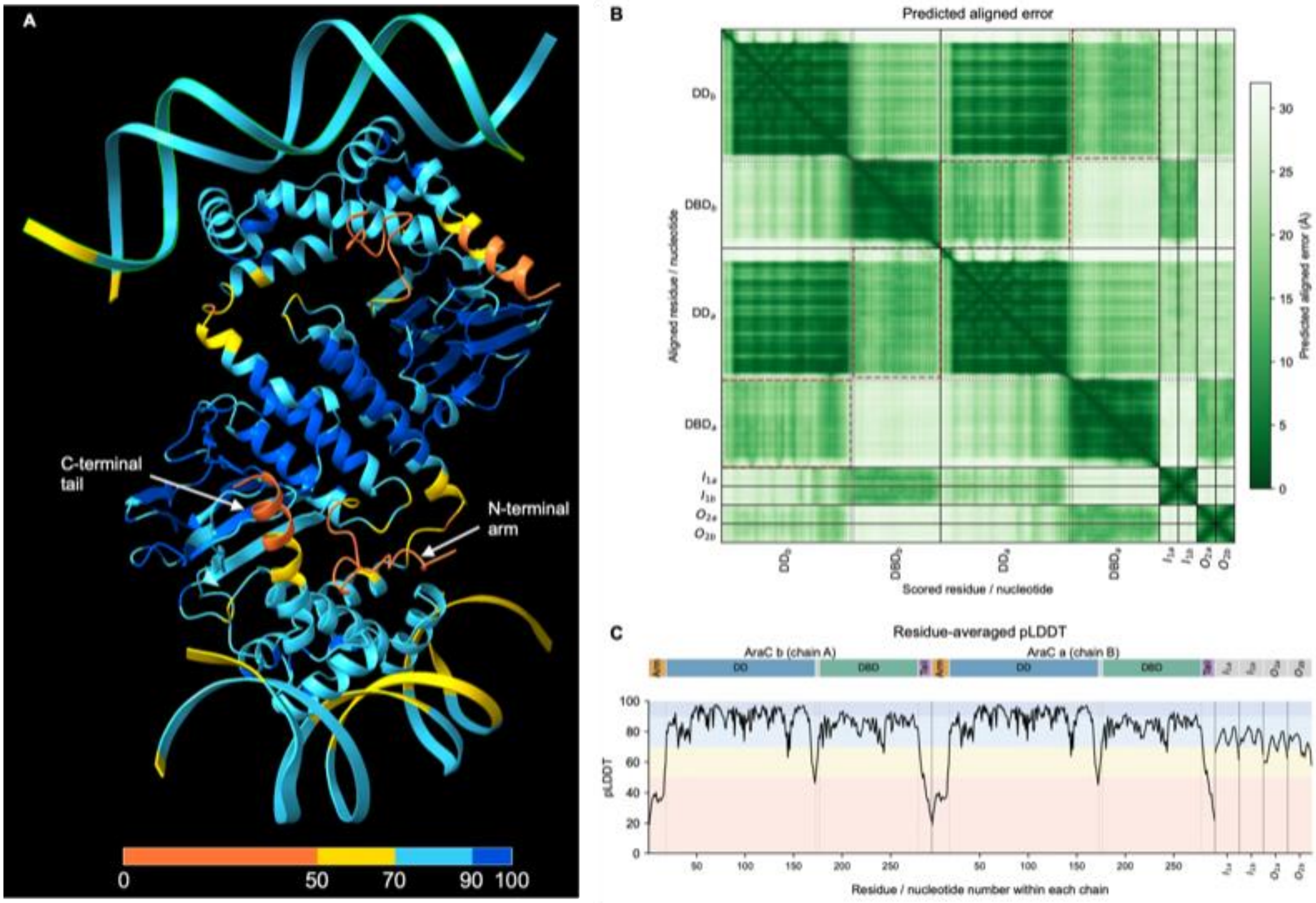


**Figure S1. Confidence assessment of the AlphaFold 3-predicted AraC–DNA complex.** (A) Predicted structure of the AraC dimer bound to the $I_1$ and $O_2$ DNA half-sites, colored by predicted local distance difference test (pLDDT) score: dark blue, very high confidence (90–100); light blue, high (70–90); yellow, low (50–70); and orange, very low (0–50). Arrows indicate the N-terminal arm and C-terminal tail. (B) Predicted aligned error (PAE) matrix. Solid black lines delineate protein and DNA chains, gray dashed lines indicate protein domain boundaries, and red dashed rectangles highlight the reciprocal trans DBD–DD interfaces. Darker green indicates lower predicted error. (C) Residue-averaged pLDDT profiles of the two AraC subunits and four DNA strands. Colored bars indicate the arm, DD core, interdomain linker, DBD core, and tail; background shading indicates confidence ranges. The globular domains are predicted with generally high local confidence, whereas their relative positioning is less certain.

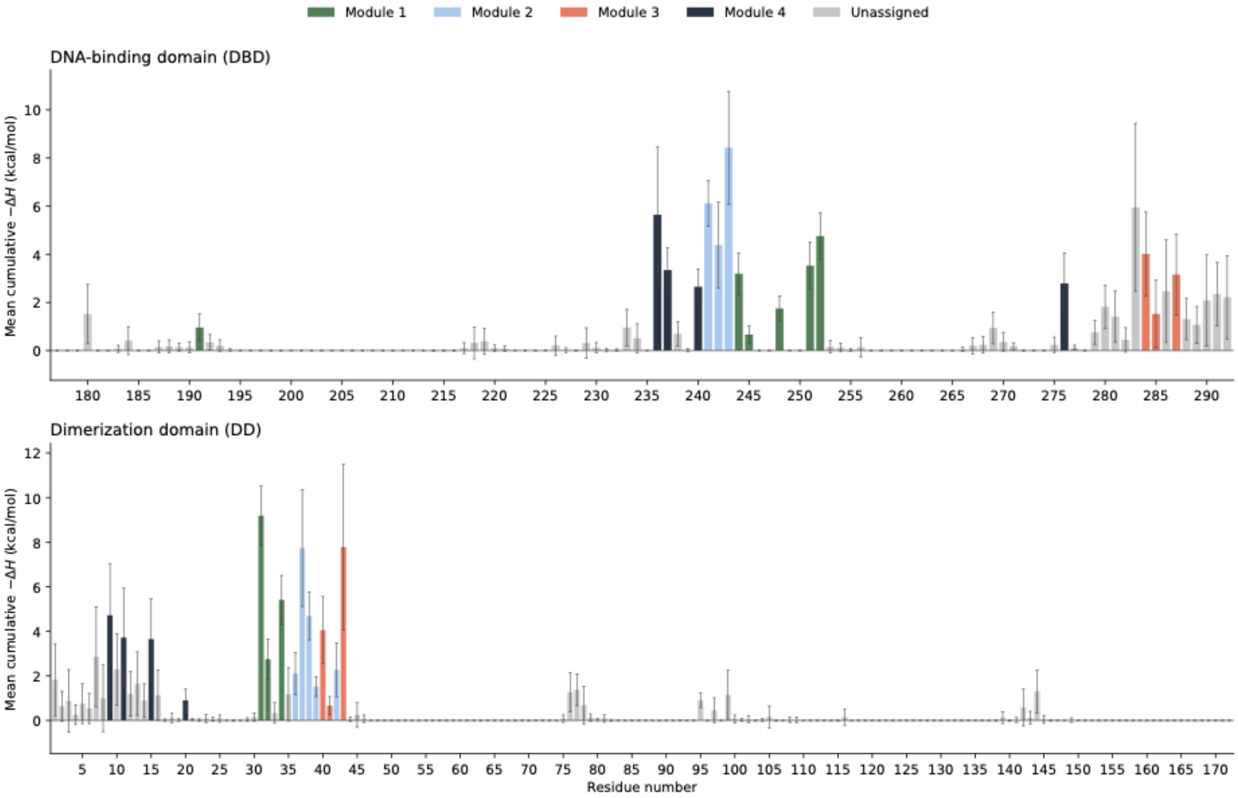


**Figure S2. Residue-level energetic contributions to the DBD–DD interfaces.** Cumulative interaction enthalpies ($\Delta H$) were calculated by summing all pairwise decomposition energies for each residue with partners in the opposing domain. Pairwise energies were pooled across available trans interfaces within each replicate; bars and error bars represent mean ± SD across 20 independent MD replicates. Positive $-\Delta H$ values indicate favorable contributions. Colors denote module assignments, with unassigned residues in gray. Module assignments were used only for coloring, not for filtering energy contributions.

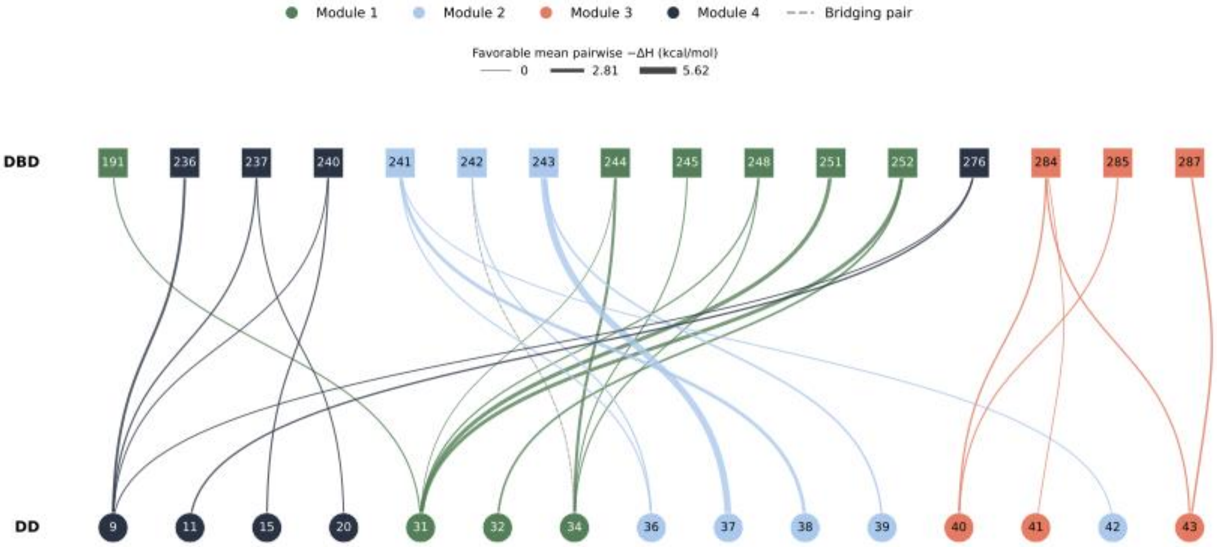


**Figure S3. Network of anchor interactions at the DBD–DD interfaces.** The 28 anchor pairs, defined by a pooled mean contact frequency of at least 40% across 20 MD replicates and the $I_1$ and $O_2$ interfaces, connect 16 DBD residues (squares, top) and 15 DD residues (circles, bottom). The 27 within-module pairs are shown as solid curves colored by module assignment; the bridging pair between M1 and M2 is shown as a dashed gray curve. Line width scales linearly with favorable mean pairwise $-\Delta H$, with a minimum width for zero or unfavorable energies. Residues are arranged in sequence order within each domain.

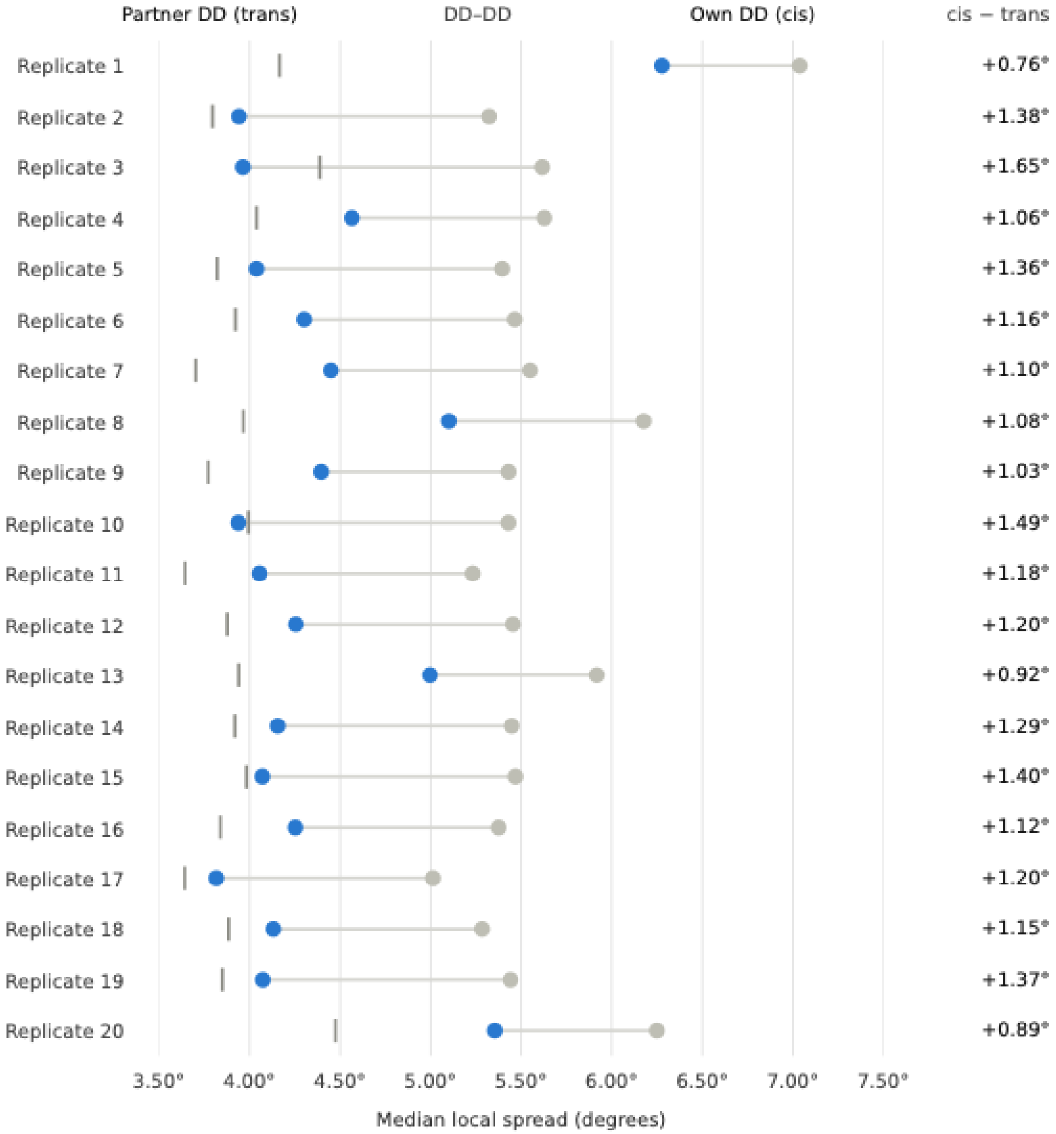



**Figure S4. Preferential orientational coupling of the DBDs to their partner DDs.** Median local angular spread of relative domain orientations within 20-ns sliding windows over 50–350 ns of each of 20 MD replicates. Blue and gray circles denote trans (partner DD) and cis (own DD) DBD–DD pairs, respectively, averaged over the two corresponding pairs within each replicate. Horizontal lines connect paired values; vertical gray ticks indicate the DD–DD reference. Cis − trans differences are shown on the right. The trans angular spread was smaller in all 20 replicates.

**Table S1.** Domain–domain interaction energies ($\Delta H$) of the AraC–DNA complex across 20 independent MD replicates.

| Replicate | DBD–DD ($O_2$) | DBD–DD ($I_1$) | DD–DD |
| --- | --- | --- | --- |
| 1 | −21.0 | −53.5 | −68.0 |
| 2 | −77.5 | −52.0 | −70.0 |
| 3 | −67.3 | −66.9 | −63.2 |
| 4 | −56.8 | −59.4 | −76.3 |
| 5 | −63.0 | −55.1 | −68.0 |
| 6 | −67.0 | −56.1 | −65.2 |
| 7 | −71.4 | −67.4 | −71.2 |
| 8 | −21.3 | −88.2 | −70.4 |
| 9 | −75.0 | −45.6 | −88.7 |
| 10 | −55.9 | −91.7 | −65.8 |
| 11 | −58.4 | −78.8 | −74.5 |
| 12 | −52.3 | −54.0 | −72.1 |
| 13 | −50.2 | −28.5 | −69.7 |
| 14 | −75.3 | −52.1 | −69.5 |
| 15 | −79.1 | −59.2 | −69.2 |
| 16 | −63.5 | −67.1 | −70.8 |
| 17 | −71.1 | −69.5 | −79.2 |
| 18 | −50.3 | −50.5 | −68.6 |
| 19 | −55.3 | −45.8 | −72.1 |
| 20 | −56.7 | −55.2 | −72.4 |
| **Mean** | **−59.4** | **−59.8** | **−71.2** |
| **SD** | **15.9** | **14.8** | **5.5** |

*Note:* All $\Delta H$ values are in kcal $mol^{-1}$. $O_2$ and $I_1$ denote the two trans DBD–DD interfaces; DD–DD denotes the dimerization interface. SD, standard deviation across 20 replicates.

**Table S2. Composition and energetic properties of the four DBD–DD interaction modules.** Contact frequencies, pairwise interaction energies, reproducibility metrics, and module assignments are provided for 28 anchor pairs identified across 20 MD replicates at the $I_1$ and $O_2$ interfaces.

**Table S3.** Contact abundance, persistence and dynamics of AraC interdomain interfaces.

| Contact class | Mean contacts per frame | Engaged frames (%) | Contact count CV | Pair turnover[a] | Exchange balance[a] | Turnover–rotation correlation (Spearman $\rho$)[a] |
| --- | --- | --- | --- | --- | --- | --- |
| Arm–DBD core | 8.74 ± 2.47 | 93.06 ± 15.23 | 0.483 ± 0.321 | 0.421 ± 0.047 | 0.499 ± 0.063 | 0.048 ± 0.053 |
| DD core–tail | 9.88 ± 3.81 | 92.49 ± 12.41 | 0.530 ± 0.326 | 0.444 ± 0.066 | 0.551 ± 0.056 | 0.039 ± 0.071 |
| Arm–tail | 5.33 ± 2.12 | 92.12 ± 11.46 | 0.607 ± 0.276 | 0.436 ± 0.067 | 0.436 ± 0.064 | 0.040 ± 0.069 |
| Core–core | 17.62 ± 2.89 | 99.28 ± 2.93 | 0.220 ± 0.097 | 0.341 ± 0.057 | 0.628 ± 0.030 | 0.165 ± 0.058 |
| Full DBD–DD | 41.57 ± 6.58 | 100.00 ± 0.00 | 0.177 ± 0.057 | 0.405 ± 0.047 | 0.750 ± 0.025 | 0.151 ± 0.071 |
| DD–DD | 44.04 ± 2.15 | 100.00 ± 0.00 | 0.080 ± 0.011 | 0.244 ± 0.017 | 0.723 ± 0.014 | 0.079 ± 0.041 |
| Arm–all DBD | 14.07 ± 3.79 | 98.28 ± 3.80 | 0.362 ± 0.159 | 0.453 ± 0.056 | 0.595 ± 0.042 | 0.061 ± 0.060 |
| Tail–all DD | 15.21 ± 3.87 | 98.95 ± 2.69 | 0.343 ± 0.144 | 0.462 ± 0.072 | 0.623 ± 0.035 | 0.061 ± 0.065 |
| Anchor | 15.63 ± 3.28 | 99.78 ± 0.77 | 0.171 ± 0.100 | 0.226 ± 0.037 | 0.537 ± 0.043 | 0.129 ± 0.042 |
| Non-anchor | 25.95 ± 5.59 | 99.93 ± 0.23 | 0.259 ± 0.076 | 0.501 ± 0.050 | 0.723 ± 0.026 | 0.122 ± 0.070 |

**Values are mean ± SD across 20 independent MD replicate trajectories.** For DBD–DD contact classes, I1 and O2 values were averaged within each replicate before calculating the ensemble mean and sample SD. The DD–DD interface was evaluated once per replicate. Contacts were defined by a heavy-atom distance ≤4.5 Å; engagement required at least one residue-pair contact. CV, coefficient of variation of contact counts within a trajectory.

[a] Calculated at a 10 ns lag, conditioned on continuous engagement at sampled frames (100 ps spacing). Pair turnover is 1 − Jaccard similarity of contact fingerprints; exchange balance is $1 - \Sigma|\text{gains} - \text{losses}|/\Sigma(\text{gains} + \text{losses})$. Spearman $\rho$ describes the within-interface rank correlation of pair turnover and relative angular displacement over the same lag windows.

The four structural classes (arm–DBD core, DD core–tail, arm–tail and core–core) partition the full trans DBD–DD interface. Arm–all DBD and tail–all DD overlap at arm–tail contacts. The arm spans residues 1–18 and the tail 278–292; the anchor class uses the same 28 selected pairs at both interfaces.
